# Shared and unique type I IFN responses across organs and single cells in mice

**DOI:** 10.64898/2026.12.09.772602

**Authors:** Miguel E. Ortiz, Alexandra I. Wells, Marley C. Caballero Van Dyke, John W. Schoggins

## Abstract

Type I Interferons (IFNs) induce a transcriptional response that promotes antiviral, antiproliferative, and adaptive immune responses. IFN-induced gene repertoires have been examined in numerous cell types and species. However, comparative assessment of IFN responses across and within the major organs of a living animal is lacking. Here, we profile systemic IFN responses across 80 samples, including bulk RNA-seq of 68 samples from 10 mouse organs and scRNA-seq of over 108,000 cells from 12 liver and lung samples. IFN induced a shared core transcriptional program across organs, but the breadth, magnitude, and coordination of gene induction varied, with heart and liver contributing disproportionately to cross-organ differences. In the liver, scRNA-seq revealed variation in IFN responses among individual hepatocytes. However, the coordinated response to IFN was broadly similar across hepatic lobule zones, and no individual genes differed in their induction between zones. Lung scRNA-seq revealed broad variation in IFN responses across 24 cell types, with fewer than 100 to more than 1,000 genes induced per population. Five alveolus-associated cell types exhibited strongly correlated core IFN gene programs but substantial differences in the magnitude of induction of individual genes. Collectively, these data provide an in vivo atlas of shared and unique responses to IFNs across diverse organs and cell types.

## Introduction

Type I IFNs induce a well-characterized transcriptional response that is most recognized for its ability to interfere with viral infection. These cytokines signal through the IFNAR1/IFNAR2 heterodimer to activate the JAK-STAT pathway, which triggers formation of ISGF3 (STAT1/STAT2/IRF9) and leads to expression of interferon-stimulated genes (ISGs). The products of these genes carry out multiple functions such as suppressing viral infection, inhibiting cell growth, and promoting adaptive immune responses^1,2^. A longstanding goal of the field has been to catalog ISG repertoires and define functions of their protein products.

Microarrays were initially used to assess the breadth of the ISG repertoire in human, chimpanzee, and mouse cells, revealing hundreds of induced transcripts^3–6^. RNA-sequencing (RNA-seq) subsequently expanded the characterization of IFN responses in cultured cells, including comparative analyses across vertebrate species^7,8^. In vivo studies have characterized IFN responses across mouse organs using reporter systems^9^ and bulk RNA-seq^10^, and across immune cell populations using microarrays^11^. More recently, single cell RNA-seq (scRNA-seq) has revealed cell-type-specific responses to IFN administration in primary cells and in vivo^12–15^. Nevertheless, a comparative assessment of IFN-induced transcriptional programs across diverse organs and their constituent cell populations remains lacking.

To address this gap, we treated mice with IFN-β, a type I IFN, for 6 h and examined the early transcriptional response across 10 mouse organs by RNA-seq. We also used scRNA-seq to define responses to IFN-β in hepatocytes and in 24 cell types of the lungs. Our data reveal that IFN responses consist of shared and unique gene programs across most organs and cell types. We identified differences at the organ and single-cell level in both the coordinated induction of IFN response genes and the expression of individual ISGs. These data provide a substantive resource of IFN responses in vivo and a foundation for functional gene testing in biologically relevant cell types and tissues.

## Results

### Organ-level IFN responses by bulk RNA-seq

To characterize type I interferon responses in different organs, we treated mice systemically with 10^6^ units IFN-β (herein ‘IFN’) or PBS via retro-orbital injection (Fig. 1A). After 6 h, organs were harvested, total RNA extracted, and bulk RNA-seq was performed. We harvested 8 organs (liver, heart, lung, kidney, brain, thymus, colon, and small intestine) from a primary cohort of mice and 2 additional organs (spleen and pancreas) from a separate cohort processed on a different day. Cohorts included 3 PBS-treated control mice and 4 IFN-treated mice with the following exceptions: there were 2 PBS-treated samples for small intestine and 3 IFN-treated samples for colon. After quality control and read mapping, we performed differential expression analysis using limma-voom, which enables cross-organ comparisons of transcriptional responses while accounting for correlations between organs from the same mouse^16^. Principal component analysis of the most variable genes across organs indicated that samples clustered primarily by organ identity, not treatment (Fig 1B).

**Figure 1.**
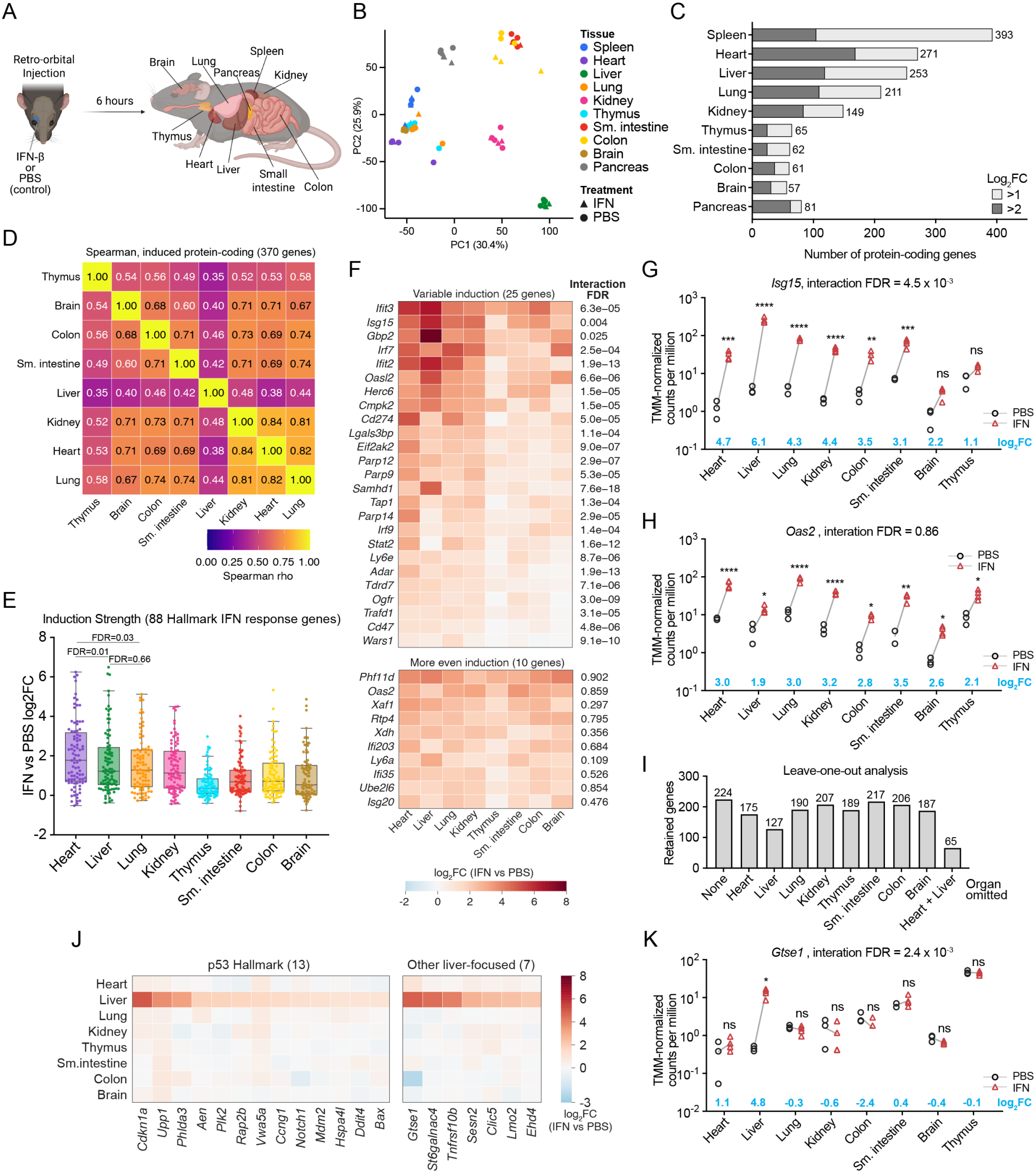
**(A)** Experimental scheme showing IFN administration and organs harvested for bulk RNA-seq. **(B)** PCA plot of top 500 variably expressed genes by organ and treatment. **(C)** Bar chart depicting the number of IFN-induced protein-coding genes in each organ with FDR < 0.05 and log_2_FC >1 or 2. Spleen and pancreas were processed separately from the primary cohort and are shown at the ends. The other eight organs are ordered by decreasing gene count at log2FC > 1. **(D)** Pairwise Spearman correlations (ρ) of the IFN-versus-PBS log_2_FC for 370 protein-coding genes induced in at least one of the eight cohort-matched organs. **(E)** IFN-versus-PBS log_2_FC for 88 Hallmark IFN-α-response genes across eight cohort-matched organs that passed expression filters. Each point represents a gene. Boxes indicate interquartile ranges, center lines indicate medians, and whiskers extend to the most extreme values within 1.5x interquartile range. FDRs are from pairwise ROAST comparisons. **(F)** Heatmap of the IFN-versus-PBS log_2_FC of selected genes with either variable (top) or more even induction (bottom) across cohort-matched organs. Interaction FDRs are from the gene-level omnibus interaction test. **(G**,**H)** TMM-normalized counts per million (CPM) of *Isg15* (G) or *Oas2* (H) across 8 organs, with data points from individual mice shown. **(I)** Leave-one-out analysis showing the number of protein-coding induced genes retained (FDR < 0.05) after one or two organs are removed from the limma-voom joint model. **(J)** Heatmap of the IFN-versus-PBS log_2_FC of selected Hallmark p53 pathway genes or other liver-focused genes across cohort-matched organs. **(K)** TMM-normalized CPM of *Gtse1* across 8 organs, with data points from individual mice shown. For G, H, and K, individual log_2_FC is denoted in blue text, and FDRs from the omnibus interaction test are noted in figure panel titles. Plotted log_2_FCs were estimated using the limma-voom joint model. For each organ, n=3 PBS-treated and 4 IFN-treated mice, except small intestine (PBS, n=3) and colon (IFN, n=3). TMM, trimmed mean of M-values. Asterisks denote FDR thresholds for the independent IFN versus PBS comparison in each organ (*FDR < 0.05, **FDR < 0.01, ***FDR < 0.001, ****FDR < 0.0001). ns indicates FDR ≥ 0.05.

Initially, each organ was analyzed independently to determine its transcriptional response. IFN primarily increases gene expression, though some genes are decreased in abundance. There are no strict operational criteria to define interferon-regulated genes. Some studies include all differentially expressed genes (DEGs) that have a statistically different (FDR < 0.05) change in abundance, regardless of the fold change^8^. Others use cutoffs such as an absolute value of log_2_ fold change (|log_2_FC|) > 1 or > 2, together with an FDR threshold, to identify genes with increased or decreased abundance^11^. To identify DEGs of all biotypes, we first used FDR < 0.05 with no fold-change cutoff as a threshold. In all organs, the response was dominated by protein-coding genes whose expression increased (Fig S1A). Spleen had the largest number of DEGs (5,394 total; 2,947 up and 2,447 down), consistent with prior studies showing that splenic and other immune cells in mice and chimpanzees are highly responsive to type I IFN after in vivo administration^5,11^. The number of DEGs in liver, heart, and lung was similar and higher than in other organs (Fig S1A). To focus on protein-encoding genes with appreciable induction in each organ, we set a threshold of log_2_FC > 1 or > 2, and FDR < 0.05 (Fig 1C, Fig S1B-K). At log_2_FC > 1, the number of ISGs ranged from 57 in brain to 393 in spleen. Increasing the threshold to log_2_FC > 2 reduced these counts by approximately 20-70% depending on the organ.

We next compared response patterns and ISG induction strength across organs. First, we used Gene Set Enrichment Analysis (GSEA) with the curated mouse Hallmark gene sets from the Molecular Signatures Database (MSigDB)^17–19^ and found that IFN response gene sets were the most enriched across all organs, as expected (Fig S2A). A subset of organs also had modest but statistically significant enrichment of other gene sets, such as p53 pathway, TNFα signaling, or inflammatory response. Next, we performed Spearman correlation analysis to compare gene rankings in the 8 batch-matched organs from the primary cohort (excludes spleen and pancreas). We used 3 different gene lists that passed expression filters in all eight organs: 1) genes of any biotype with a significant overall response to IFN (FDR < 0.05; 1062 genes), 2) protein-coding genes with log_2_FC > 1 and FDR < 0.05 in at least one organ (370 genes), 3) genes from the curated Hallmark IFN-α-response set (88 of the 94-gene set). The Spearman rho ranges for sets 1, 2, 3 were 0.32-0.83, 0.35-0.84, and 0.51 to 0.93, respectively (Fig 1D, Fig S2B-C), reflecting overall positive correlation across all organ pairings. Certain pairs like lung-heart, lung-kidney, and heart-kidney showed very high correlation regardless of gene list. In the 370-gene list, the rho values of liver paired with all other organs were consistently lower than those for non-liver organ pairings (Fig 1D), suggesting that protein-coding gene responses in liver may diverge from those in other organs.

Across this gene set, induction was broadly shared among organs but varied in magnitude, with liver and heart generally exhibiting the strongest responses (Fig S2D). Lastly, we compared induction strength of the 88 Hallmark IFN-α response genes. Organs with greater numbers of induced genes, including heart, liver, and lung, generally had stronger and more broadly distributed induction of the genes in this set (Fig 1E). Heart had the highest interquartile range of log_2_FC (0.7-3.1), and thymus had the lowest (0.1-0.9). To determine whether induction strengths were statistically different, we used rotation gene set testing (ROAST)^20^ on the 88-gene set in heart, liver, and lung, which we chose because they had similar numbers of induced genes (Fig 1C). This analysis indicated that induction of this gene set in heart was statistically greater than in lung or liver (Fig 1E, Fig S2E).

We next used an interaction analysis to formally test whether gene-level IFN responses were different across organs. We defined a significant difference as a gap of at least 1 log_2_FC between the largest and smallest organ-specific responses. The limma-voom joint model included 29,358 genes. Among protein-coding genes induced in at least one organ (log_2_FC > 1 and FDR < 0.05), 224 showed statistically significant differences in IFN response across organs (interaction FDR < 0.05). For example, *Isg15, Gbp2, Ifit2*, and *Irf7* showed variable induction across organs, whereas *Phf11d, Oas2*, and *Rtp4* mRNA were induced more evenly (Fig 1F-H). Among the 224 selected interaction genes, 192 had their largest IFN-versus-PBS log_2_FC in liver or heart. We therefore repeated the interaction model using a ‘leave-one-out’ sensitivity analysis to determine if any organs preferentially drive the observed gene-level differences. Omitting liver reduced the number of significantly different genes from 224 to 127, and omitting both liver and heart further resulted in only 65 retained genes (Fig 1I). These results indicate that liver and heart contribute disproportionately to the differential cross-organ responses detected in this dataset. Indeed, genes meeting our induction criteria only in liver included members of the Hallmark p53 pathway (Fig. 1J), together with additional genes such as *Gtse1* (Fig. 1K), which is also p53-inducible in murine cells but is not typically considered a classical ISG^21^. These findings suggest a unique liver-focused IFN response that includes p53-associated genes.

To validate these data, we repeated the IFN treatment in eight mice, four of which were euthanized at 6 h for organ RNA extraction, and the other four at 24 h for protein analysis. For each set of mice, two were treated retro-orbitally with IFN and the other two with PBS. RT-qPCR analyses confirmed the differential induction of *Irf7* across organs and selective induction of *Gtse1* in liver (Fig S3A-B). Western blot analysis at the later time point revealed differential induction of ISG15 and ISGylation, IFIT2, and GBP2 across organs (Fig S3C-D). Together, these data indicate that systemic IFN treatment in mice elicits a core shared transcriptional response across the organs examined, with organ-dependent differences in the repertoire of induced genes and the magnitude of their induction.

### Single-cell IFN responses across hepatocyte zones

To complement the bulk RNA-seq, we sought to determine the nature of IFN responses in a single cell type within an organ. We chose liver because of the differential IFN responses that we uncovered from the bulk RNA-seq. Additionally, its cellular composition is dominated by hepatocytes, which are easy to isolate. We administered 10^6^ units IFN or PBS retro-orbitally into 3 mice per group. After 6 h, we harvested liver and made single-cell suspensions that were then centrifugally enriched for hepatocytes (Fig 2A). We performed scRNA-Seq, and cells from all 6 mice were clustered and annotated based on established markers^22^. Small numbers of non-hepatocyte cells were detected, and these were filtered bioinformatically to isolate hepatocytes (Fig S4A,B). The total number of hepatocytes for analysis was 56,343 (~5,000-15,000 per mouse). Hepatocytes are spatially organized in hepatic lobules along the portal-to-central axis into three classical zones: periportal (zone 1), mid-lobular (zone 2), and pericentral (zone 3)^23^. We assigned cells to these zones based on zonation markers^22,24^ (Fig 2B,C). As expected based on the architecture of the hepatic lobules, the numbers of cells in each zone decreased from zone 1 to 3, and IFN had no effects on zonal cell numbers (Fig 2D). We determined the number of induced protein-coding genes (log_2_FC > 1 or > 2, and FDR < 0.05) in each zone using a standard DESeq2 pipeline^25^ and observed that the number of induced genes was similar across the three zones (Fig 2E, Fig S4C-E).

**Figure 2.**
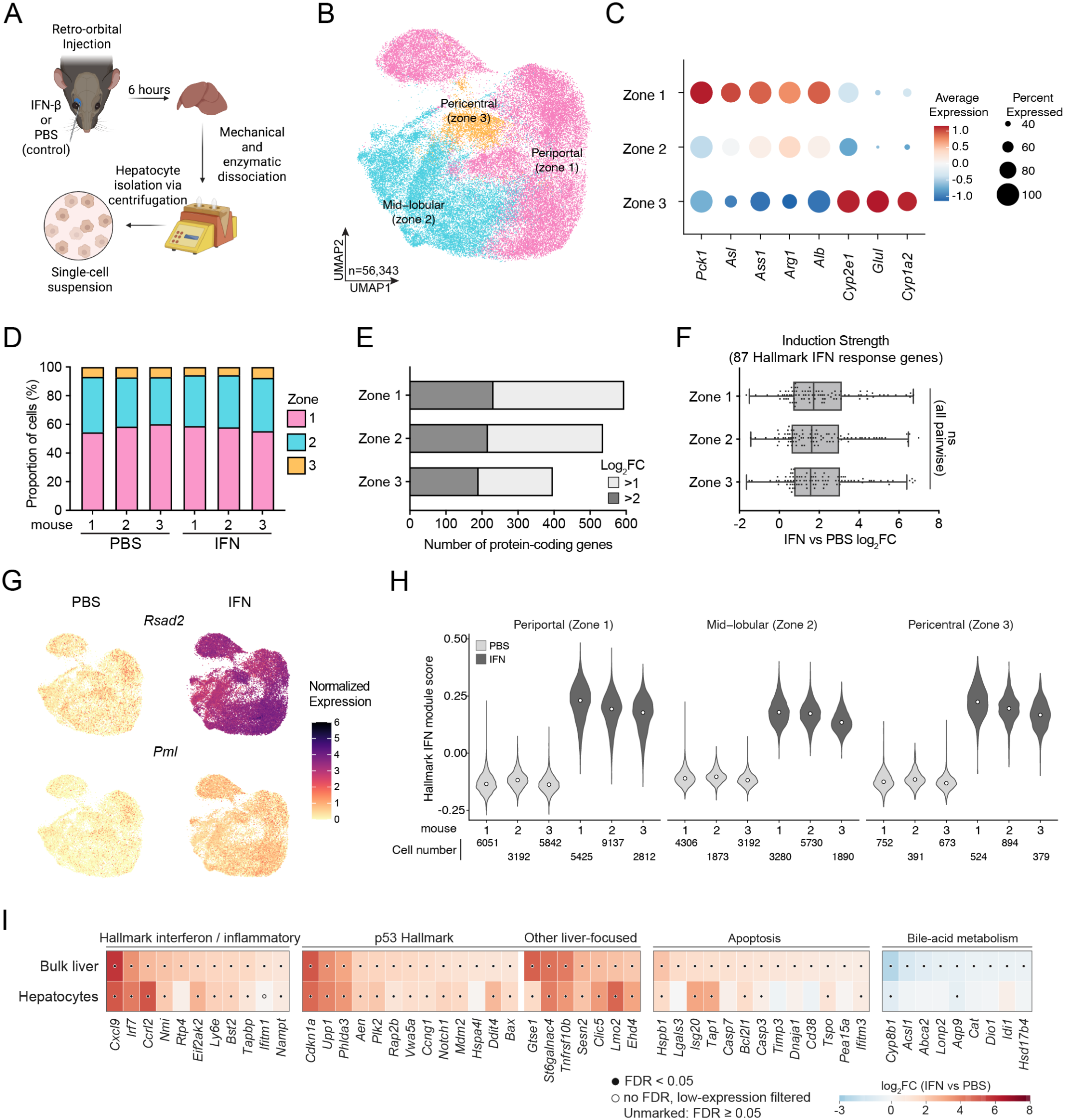
**(A)** Experimental scheme showing IFN administration and hepatocyte isolation for scRNA-seq. **(B)** UMAP plot of 56,343 hepatocytes from PBS- and IFN-treated mice (3 per group), colored by hepatic lobule zones. **(C)** Dot plot of marker genes that follow a gradient of expression in liver zones. **(D)** Proportion of hepatocytes in each zone, separated by mouse. **(E)** Bar chart depicting the number of induced protein-coding genes in each zone with FDR < 0.05 and log_2_FC >1 or 2. **(F)** IFN-versus-PBS log_2_FC for 87 Hallmark IFN-α-response genes across hepatocyte zones. Each point represents a gene. Boxes indicate interquartile ranges, center lines indicate medians, and whiskers extend to the most extreme values within 1.5x interquartile range. FDRs are from pairwise ROAST comparisons. **(G)** UMAP plots of *Rsad2* and *Pml* log-normalized RNA expression. **(H)** Violin plots of ISG module scores for 56,343 hepatocytes from PBS- or IFN-treated mice. Scores represent mean log-normalized expression of 94 Hallmark IFN-α-response genes relative to expression-matched control genes. Each violin represents cells from one mouse within one liver zone. White points indicate median scores. **(I)** Heatmap of IFN-versus-PBS log_2_FC for 53 selected genes in bulk liver and hepatocyte pseudobulked scRNA-Seq data. Pathways identified by GSEA in bulk liver guided gene selection. Log_2_FC was calculated using limma-voom for bulk liver and DESeq2 with apeglm shrinkage for hepatocytes. Black dots indicate significant IFN-versus-PBS changes within each dataset (FDR < 0.05); an open circle indicates an unavailable FDR. Bulk liver, n = 3 PBS-treated and 4 IFN-treated mice; hepatocytes, n = 3 mice per group.

GSEA using Hallmark gene sets identified similar enrichment of IFN response gene sets across zones, as well as other pathways identified in the liver bulk RNA-seq data, including p53 pathway, TNFα signaling, and inflammatory response (Fig S4F). To visualize gene-level response patterns across zones, we defined a common set of 633 protein-coding genes that passed expression filters in all three zones and were induced in at least one zone (log_2_FC >1 and FDR < 0.05, based on zone-specific limma-voom analyses). These genes showed broadly similar patterns of induction across the three hepatocyte zones (Fig S4G). We then compared induction strength of 87 Hallmark IFN-α-response genes that passed expression filters. Using limma-voom and ROAST analysis, we did not detect significant differences in induction strength of this gene set between zones (Fig 2F, S4H). We also used an interaction analysis to test directly whether individual genes exhibited zone-dependent IFN responses. None of the 20,251 genes that passed expression filters met the criteria for an interaction FDR < 0.05, suggesting that gene-level IFN responses are similar across zones.

We next examined the expression of individual ISGs across hepatocytes. UMAP visualization of *Rsad2* and *Pml* showed increased expression across all three zones following IFN treatment (Fig 2G), despite their differing magnitudes of induction. To examine single cell responses beyond individual genes, we calculated an ISG module score for each cell based on the 94 Hallmark IFN-α-response genes. The score represents average log-normalized expression relative to background genes with matched expression. Module scores shifted upward with IFN treatment in all three zones (Fig 2H). The broad score distributions in IFN-treated mice suggest heterogeneity in ISG expression among individual cells. Finally, to assess concordance of data sets, we compared pseudobulked scRNA-seq data of hepatocytes to bulk RNA-seq data of the whole liver. Across GSEA pathways that were significantly enriched in both data sets, there was strong agreement in log_2_FC effects of individual genes. This included increases in Hallmark IFN response, p53, and apoptosis genes, and decreases in bile acid metabolism genes (Fig 2I).

### Single-cell IFN responses across lung cell types

To understand single-cell IFN responses in an organ that has greater cellular diversity, we focused on the lungs. We administered 10^6^ units IFN or PBS intranasally into 3 mice per group and after 6 h, harvested lungs and made single cell suspensions (Fig 3A). scRNA-seq was performed, and cells from all 6 mice were clustered and annotated based on established markers^26–30^ (Fig 3B, Fig S5A). After quality control and filtering, the total number of lung cells for analysis was 51,681 (~6,800-10,000 per mouse). We identified 24 distinct cell types, 6 epithelial, 5 endothelial, 5 mesenchymal, and 8 immune, and their relative proportions were generally consistent across treatments and mice (Fig 3C). We first compared IFN responses across these four broad groups, which provided larger cell numbers and greater RNA coverage in each mouse. Principal component analysis separated the four groups and revealed IFN-associated shifts within each group (Fig 3D). The number of induced protein-coding genes in the four groups with log_2_FC > 1 and FDR <0.05 ranged from 512 in immune cells to 1,001 in epithelial cells (Fig 3E). Those numbers decreased in all groups by more than 60% at log_2_FC > 2 and FDR < 0.05. ROAST analysis using a joint limma-voom model revealed that immune cells had comparatively lower coordinated induction of 88 Hallmark IFN-α-response genes relative to the other 3 cell groups (Fig 3F, Fig S5B). These responses could reflect differences in cellular composition, anatomical location, and IFN exposure, particularly in the immune compartment, which includes both resident and circulating populations. We therefore examined the 24 annotated populations individually before focusing cross-population comparisons on five cell types associated with the lung alveoli.

**Figure 3.**
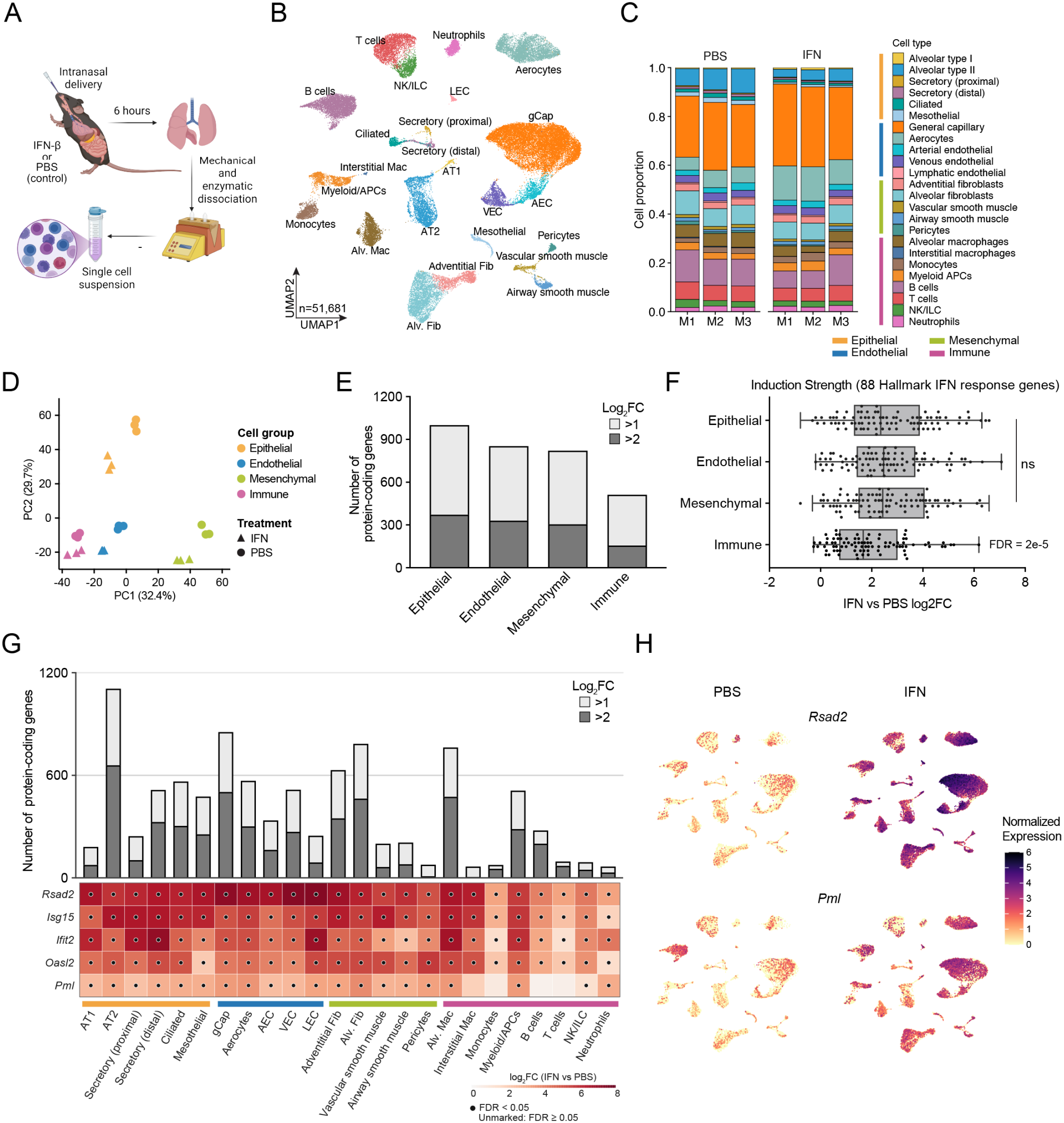
**(A)** Experimental scheme showing IFN administration and lung cell isolation for scRNA-seq. **(B)** UMAP of 51,681 lung cells from PBS- and IFN-treated mice (3 per group), colored by 24 annotated cell populations. AT1/AT2, alveolar type I/II epithelial cells; gCap, general capillary endothelial cells; AEC, arterial endothelial cells; VEC, venous endothelial cells; LEC, lymphatic endothelial cells; NK/ILC, natural killer cells/innate lymphoid cells; APCs, antigen-presenting cells; Mac, macrophages; Fib, fibroblasts; Alv., alveolar. **(C)** Proportion of cells in each population, separated by mouse. **(D)** PCA plot of top 500 variably expressed genes by cell group and treatment. **(E)** Bar chart depicting the number of induced protein-coding genes in each cell group with FDR < 0.05 and log_2_FC >1 or 2. **(F)** IFN-versus-PBS log_2_FC for 88 Hallmark IFN-α-response genes across the four lung cell groups. Each point represents a gene. Boxes indicate interquartile ranges, center lines indicate medians, and whiskers extend to the most extreme values within 1.5x interquartile range. FDRs are from pairwise ROAST comparisons. **(G)** (Top) Bar chart depicting the number of induced protein-coding genes in the 24 lung cell types with FDR < 0.05 and log_2_FC >1 or 2. (Bottom) Heatmap of DESeq2/apeglm-shrunken log_2_FC (IFN-versus-PBS) for selected genes across lung cell types. Black dots indicate significant differential expression within each cell type (FDR < 0.05; n = 3 mice per group). **(H)** UMAP plots of *Rsad2* and *Pml* log-normalized RNA expression.

Across the 24 cell types, the number of protein-coding genes induced by IFN (log_2_FC > 1, and FDR < 0.05) ranged from less than 70 to more than 1,100, with fibroblasts, general capillary endothelial cells, alveolar type II cells, and alveolar macrophages having the greatest numbers of induced genes (Fig 3G). As in the four broad groups, the number of induced genes across most cell types was lower with a more stringent log_2_FC > 2 threshold. GSEA identified enrichment of Hallmark IFN response gene sets across all lung cell types and selective enrichment of other pathways such as TNFα signaling, inflammatory response, and IL6 signaling in cell types that generally had the highest number of induced genes (Fig S5C). Across all 24 cell populations, selected ISGs, including *Rsad2, Isg15, Ifit2, Oasl2*, and *Pml*, showed widespread induction, although the magnitude varied across genes and cell types (Fig 3G, H). Consistent with the broad group analysis, several immune populations showed lower log_2_FC of these ISGs relative to other cell types.

These descriptive patterns prompted us to formally test whether IFN responses differed between lung cell types. We limited the limma-voom interaction pipeline to cells within or in close proximity to alveoli, including alveolar macrophages (2,285 cells), aerocytes, a specialized capillary endothelial cell type (5,140 cells), general capillary endothelial cells (15,231 cells), alveolar II cells (3,074 cells), and alveolar fibroblasts (3,956 cells) (Fig 4A). Two other alveoli-proximal cells, alveolar type I (325 cells) and pericytes (390 cells), were excluded due to limited cell numbers and RNA expression across mice. We used Spearman correlation analysis to compare the rankings of two gene sets across the five cell types: 1) protein-coding genes with log_2_FC > 1 and FDR < 0.05 in at least one cell type (1,444 genes) and 2) genes from the Hallmark IFN-α-response set that passed expression filters for all the five cell types (83 genes). Induction patterns of the 83 IFN response genes were strongly correlated across all five cell types (rho = 0.85-0.95) (Fig 4B). Correlations across the broader set of 1,444 IFN-induced protein-coding genes were lower and more variable (rho = 0.36-0.88), with the strongest concordance between the two endothelial populations, general capillary endothelial cells and aerocytes. ROAST analysis using the joint limma-voom model revealed that all five cell types had a similar coordinated magnitude of induction of the 83 Hallmark IFN-α-response genes (Fig 4C). An interaction analysis revealed that among protein-coding genes induced in at least one cell type (log_2_FC > 1 and FDR < 0.05), 929 showed statistically significant differences in IFN response across the five cell types (interaction FDR < 0.05). For example, *Mx1, Cxcl10*, and *Slfn8* showed variable induction across the five cell types, whereas *Ifit1, Ifit3*, and *Mx2* were more evenly induced (Fig 4D-F). To examine single-cell responses beyond individual genes, we calculated an ISG module score as described above. Module scores shifted upward with IFN treatment in all five cell types (Fig 4G). The broad score distributions in the IFN-treated groups suggest heterogeneity in ISG expression among individual cells. We next asked whether baseline expression of Hallmark IFN-α-response genes differed across the five cell types. Raw read counts for all 94 genes in this set were normalized using the trimmed mean of M-values (TMM) method and converted to counts per million (CPM)^31^. The mean log_2_(TMM CPM +1) across this gene set was calculated for each cell type in each PBS-treated mouse. Average baseline expression was highest for the two endothelial populations, followed by alveolar macrophages and alveolar fibroblasts, with lower expression in alveolar type II cells (Fig 4H). Of the 94 genes, 24 met criteria for higher baseline expression in either a single population or both endothelial populations relative to the remaining populations (Fig 4I). Examples include elevated baseline expression of *Lamp3* in alveolar type II cells, *Trim25* in alveolar macrophages, *Tmem140* in endothelial cells, and *Ifit2* in alveolar fibroblasts. Notably, 16 of the 24 qualifying genes were more highly expressed at baseline in one or both endothelial populations.

**Figure 4.**
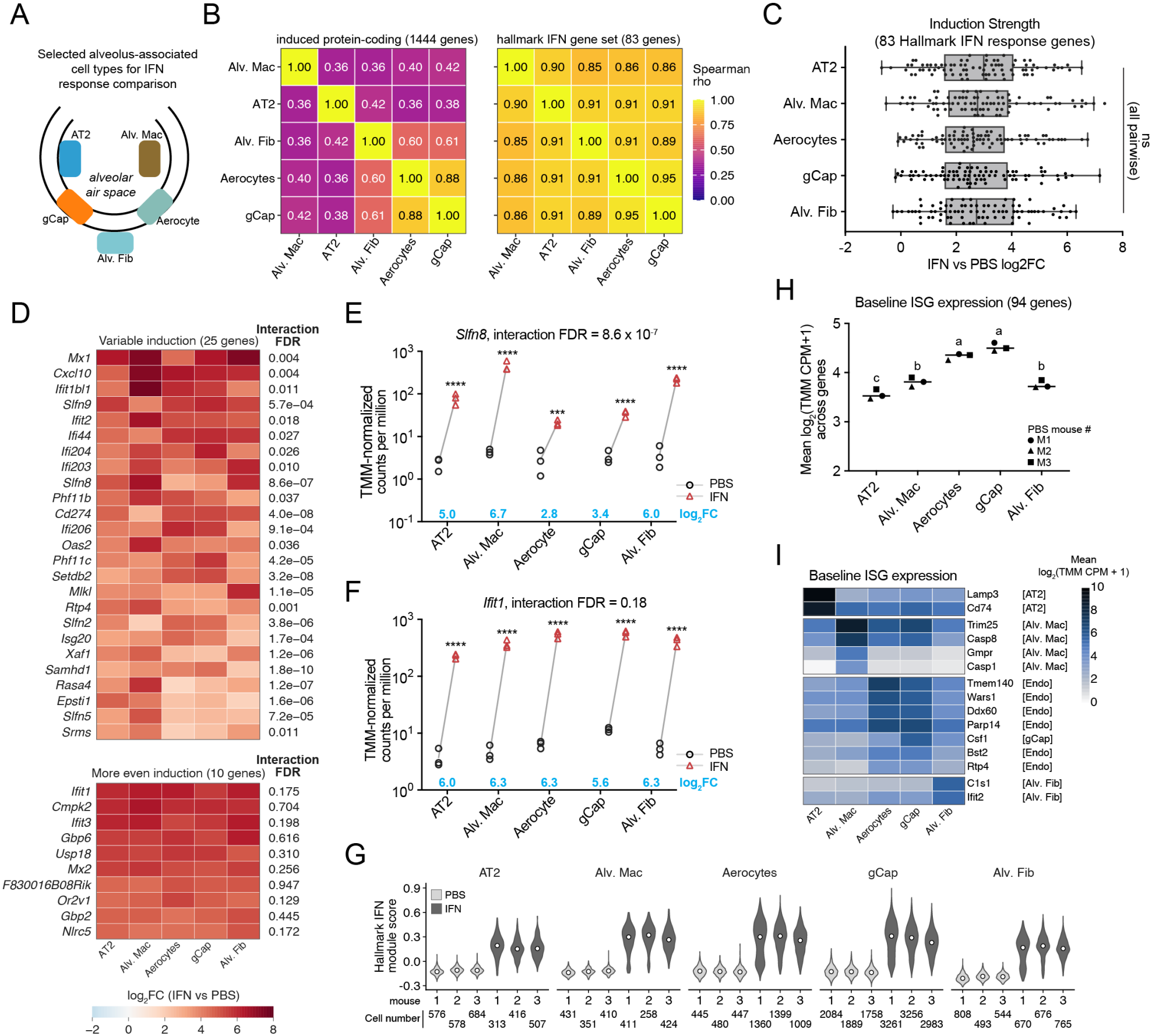
**(A)** Diagram showing lung alveolus with five associated cell types. AT2, alveolar type II epithelial cells; gCap, general capillary endothelial cells; Alv. Fib, alveolar fibroblasts; Alv. Mac, alveolar macrophages. **(B)** Pairwise Spearman correlations (ρ) of the IFN-versus-PBS log_2_FC for 1444 protein-coding genes induced in at least one of the five populations and passing expression filtering in all five (FDR < 0.05; left) or 83 Hallmark IFN-α-response genes (right). Both gene sets passed expression filtering in all five cell types. **(C)** IFN-versus-PBS log_2_FC for 83 Hallmark IFN-α-response genes across the five cell types. Each point represents a gene. Boxes indicate interquartile ranges, center lines indicate medians, and whiskers extend to the most extreme values within 1.5x interquartile range. FDRs are from pairwise ROAST comparisons. **(D)** Heatmap of the IFN-versus-PBS log_2_FC of selected genes with either variable (top) or more even induction (bottom) across the five cell types. Interaction FDRs are from the gene-level omnibus interaction test. n = 3 mice per group. **(E, F)** TMM-normalized CPM of *Slnf8* (E) or *Ifit1* (F) across the five cell types, with data points from individual mice shown. Individual log_2_FC is denoted in blue text, and FDRs from the omnibus interaction test are noted in figure panel titles. Plotted log_2_FCs were estimated using the limma-voom joint model. Asterisks denote FDR thresholds for the independent IFN versus PBS comparison in each cell type (*FDR < 0.05, **FDR < 0.01, ***FDR < 0.001, ****FDR < 0.0001). ns indicates FDR ≥ 0.05. **(G)** Violin plots of ISG module scores for 29,686 alveoli-associated cells from PBS- or IFN-treated mice. Scores represent mean log-normalized expression of 94 Hallmark IFN-α-response genes relative to expression-matched control genes. Each violin represents cells from one mouse within one cell type. White points indicate median scores. **(H)** Basal expression of 94 Hallmark IFN-α-response genes across the five cell types. Each point represents the mean log_2_(TMM CPM + 1) of the 94 genes for one PBS-treated mouse (n = 3). Symbols represent individual mice, and bars indicate group means. Pairwise comparisons were matched by mouse, with Tukey adjustment across all ten comparisons. Cell types sharing a letter were not significantly different; all other pairwise comparisons had Tukey-adjusted P < 0.05. **(I)** Heatmap of 15 of 24 Hallmark IFN-response genes with higher baseline expression in one cell type or in both endothelial populations relative to the remaining populations, as indicated in brackets. Expression is shown as mean log_2_(TMM CPM + 1) across three PBS-treated mice.

## Discussion

The mouse is the most widely used animal model in virology and immunology. Modeling viral pathogenesis in mice often requires ablation of IFN signaling, a strategy that has been used for over 30 years^32^. Nonetheless, our understanding of ISG repertoires across and within organs of this species remains limited. Accordingly, this study provides an atlas-like resource of IFN-induced transcriptional responses across multiple organs and cell types in the mouse. Across bulk RNA-seq and scRNA-seq studies, we find a shared ISG response that consists of classical ISGs, many of which are associated with antiviral responses. Outside of the shared response, we also observe that some organs and cell types have unique ISG programs. Similar conclusions were drawn in a study that examined the transcriptional response to pegylated human IFNα at a 16 h time point in transgenic mice expressing human IFNAR^10^. However, certain patterns in that study were distinct from what we observed. For example, Wang et al. found that heart had reduced ISG responses relative to lung and liver, whereas we observed that the heart was one of the more IFN-responsive organs. The differences may be attributed to their mouse model versus ours (humanized vs. wild type), the route of IFN delivery (subcutaneously vs. intravenous), the IFN subtype (α vs. β), or the time point (16 h vs. 6 h).

Pseudobulk analysis revealed broadly similar IFN responses among hepatocytes from the three hepatic lobule zones, with no detectable zone-specific differences in ISG induction. In contrast, comparisons among lung cell types revealed substantial differences in both the number of induced genes and the magnitude of induction of individual genes. Both lung and liver individual cells also had heterogeneous responses to an ISG module consisting of hallmark IFN response genes, even within the same cell type. However, we do not have the ability to assess both baseline and IFN-induced states in the same cell, or to fully control for technical variability in the assay. Therefore, whether this heterogeneity is biological or technical in nature cannot be accurately assessed in our models.

A limitation of our models is that intravenous or intranasal administration of IFN does not reflect the physiological IFN response that would occur in situ during a viral infection. Even though IFN responses in our single-cell data exhibit heterogeneity, the responses during a viral infection would likely be even more heterogeneous due to differences in the spatial and temporal dynamics of the viral population^33,34^. We also collected transcriptome data at a single time point, 6 h, to capture early IFN responses while limiting later secondary responses. However, the onset, peak, and duration of IFN-induced gene expression vary among cell types and individual genes^11,14,35^. Some of the differences observed in our study may reflect variation in response timing, and additional time points would likely be needed to capture expression peaks.

Our data on responses to exogenous IFN administration may have particular relevance in the context of therapeutic IFN exposure. Organ- and cell-type-specific IFN response profiles may provide a reference for studying gene programs that are induced or altered during IFN-based treatment of viral hepatitis^36,37^ or inhaled IFN-β approaches for respiratory viral infections^38^. These gene profiles may also help prioritize candidate genes and cell populations for investigating tissue injury associated with systemic IFN-β treatment for multiple sclerosis^39^ or dysregulated IFN signaling in interferonopathies^40^.

## Acknowledgements

The authors thank Maria Hurskainen for lung processing advice and Gabriella Quinn for helpful discussion on scRNA-seq analysis.

## Author contributions

Conceptualization: AIW and JWS; Investigation: MEO, AIW, and MCC; Software, Formal Analysis, Visualization, Writing – Original Draft, Writing – Reviewing and Editing: MEO, AIW, and JWS; Project coordination, Funding acquisition: JWS.

## Data availability

All code and sequencing data will be made available in public repositories upon acceptance.

## Materials and Methods

### Mice

Animal studies were carried out in specific-pathogen-free barrier facilities managed and maintained by the UTSW Animal Resource Center. Facilities were maintained within a temperature range of 68-79 °F and at a humidity of 30-70% on a 12 h dark/12 h light cycle. All procedures used in this study complied with federal and institutional guidelines enforced by the UTSW Institutional Animal Care and Use Committee (IACUC) and the UTSW Institutional Biosafety Committee and were granted institutional approval after veterinary and committee review (protocol #2016-101828).

### Interferon Treatments

For bulk RNA-seq, validation studies, and liver single-cell RNA-seq, 6-week-old C57BL/6 mice were anesthetized with 2-4% inhaled isoflurane using a rodent anesthesia device and treated with 100 µL of PBS or mouse IFN-β (1 x 10^6^ units, cat no. 12405, PBL) by the retroorbital route. Organs were harvested 6 h after treatment and processed as stated below. For lung single-cell RNA-seq, 6-week-old C57BL/6 mice were weighed and then intraperitoneally injected with an anesthetic cocktail of 80 mg kg^-1^ ketamine and 6 mg kg^-1^ xylazine diluted in PBS. Anesthetized mice were inoculated intranasally with 30 µL of PBS or mouse IFN-β (1 x 10^6^ units, cat no. 12405, PBL). After 6 h, lungs were processed as stated below.

### RT-qPCR

Reverse transcription of RNA was performed using the SuperScript IV First-Strand Synthesis System (cat no. 18091050, Invitrogen) according to the manufacturer’s protocol. Quantitative real-time PCR was performed using Luna Universal qPCR Master Mix (cat no. M3003, NEB) on a QuantStudio 6 Fast Real-Time PCR System (Applied Biosystems). Primers used were Qiagen QuantiTect Primers: *Hprt* (GeneGlobe ID: QT00166768), *Irf7* (GeneGlobe ID: QT00245266), and *Gtse1* (GeneGlobe ID: QT00117754). Relative gene expression was quantified using the comparative C_T_ method with PBS-treated controls.

### Protein isolation and western blotting

Organs were collected in 600 µL of RIPA (cat no. 89900, Thermo Scientific) containing 1x complete protease inhibitor cocktail (cat no. 04693159001, Roche) and homogenized with a single 3.5 mm stainless steel UFO bead in a Bullet Blender (NextAdvance). Samples were centrifuged for 5 minutes at 10,000 x g and the supernatant was transferred to a new tube. Samples were frozen at −80 °C until the BCA assay. For the BCA assay, homogenates were thawed on ice and protein concentration was quantified with a BCA protein assay kit (cat no. 23227, Thermo Scientific). Homogenates were diluted to 5 µg/µL and mixed to a final concentration of 1x SDS loading buffer (0.2 M Tris-Cl pH 6.8, 5% SDS, 25% glycerol, 0.025% bromophenol blue, and 6.25% β-mercaptoethanol), heated to 95 °C for 5 minutes, and frozen at −20 °C until use.

For each sample, 20 µg of protein was loaded and run on 4-20% Mini-PROTEAN TGX Stain-Free precast gels (cat no. 17000435, Bio-Rad) and transferred to nitrocellulose membranes using a Trans-Blot Turbo system (Bio-Rad). After transfer, membranes were imaged on the Bio-Rad ChemiDoc Imaging System on the stain-free gel blot setting to record total protein levels. Membranes were washed in Tris-buffered saline with Tween-20 (TBS-T [20 mM Tris, 150 mM NaCl, 0.1% Tween-20]) followed by incubation in 5% milk (cat no. M17200-500, Research Products International) in TBS-T for 30 minutes at room temperature. Membranes were incubated with primary antibodies in 5% milk overnight. The primary antibodies were as follows: ISG15 (1:1,000, cat no. ab315281, Abcam), IFIT2 (1:1,000, cat no. 12604-1-AP-20UL, Proteintech), and GBP2 (1:1,000, cat no. ab324736, Abcam). Membranes were washed three times with TBS-T for 5 minutes each. Secondary antibody (Goat anti-Rabbit 800CW, [LI-COR], 1:5,000) diluted in 5% milk was incubated with membranes for 45 min. Membranes were then washed three times with TBS-T by rocking for 5 min. Proteins were visualized using the LI-COR Odyssey FC imaging system.

### Protein Quantification in Fiji

Western blot protein abundance was quantified using Fiji/ImageJ (National Institutes of Health)^41^. Images were analyzed using identical rectangular regions of interest (ROIs) encompassing the protein-containing region of each lane. When necessary, images were inverted to ensure that protein-associated signals corresponded to higher pixel intensities. Integrated density was measured for each lane, and background-corrected total protein intensity was calculated by subtracting the ROI area multiplied by the mean background intensity of an empty well from the integrated density. For quantification of individual ISG products, membrane images were analyzed with identically sized ROIs positioned around the target band. Band intensities were quantified by integrated density and corrected for local background. Background-corrected band intensities were normalized to the background-corrected total protein intensity to account for differences in protein loading and transfer efficiency. Normalized protein abundance was calculated for each mouse and then averaged separately within the PBS and IFN treatment groups before calculating fold induction. For each organ, relative abundance of each ISG product was determined by dividing the average normalized protein abundance by the mean normalized abundance of the PBS-treated control. Fold induction following IFN treatment was calculated as the ratio of the mean normalized protein abundance in IFN-treated samples to that in PBS-treated controls.

### Bulk RNA-seq organ processing and RNA extraction

Six hours after treatment, mice were euthanized using CO_2_ inhalation followed by cervical dislocation, and organs were excised using aseptic technique (brain, lungs, spleen, liver, heart, kidney, pancreas, colon, small intestine, and thymus). Organs were placed into 600 µL of TRIzol (cat no. 15596018, Invitrogen) except for the spleen and pancreas. The spleen and pancreas were placed into 2-5 mL of RNAlater (cat no. R0901, Sigma-Aldrich), frozen at −80 °C overnight, and then placed into 600 µL of TRIzol. All samples were homogenized with a single 3.5 mm stainless steel UFO bead in a Bullet Blender (NextAdvance) for 2-3 minutes on the highest setting. Samples were centrifuged at 10,000 x g for 30 seconds before being aliquoted into new tubes. For each organ, RNA was extracted from all 600 µL of TRIzol and the resulting RNA was pooled for sequencing. Each organ was divided into specific volumes based on recommended total RNA concentrations for the RNeasy column and then diluted up to 1 mL of TRIzol total. 200 µL of chloroform (cat no. C2432, Sigma-Aldrich) was added, and the samples were incubated for 2 minutes at room temperature. Samples were centrifuged at 12,000 x g for 15 minutes at 4 °C and the aqueous phase was separated for extraction with the RNeasy Mini Kit (cat no. 74104, Qiagen), according to the manufacturer’s protocol, including the optional DNase I treatment. After final elution, all RNA from each organ/sample was then pooled for sequencing or frozen at −80 °C for use in RT-qPCR in the set of mice used for validations.

### Bulk RNA sequencing

Extracted RNA from organs was sent to Novogene for library prep and sequencing. Briefly, messenger RNA was purified from total RNA using poly-T oligo-attached magnetic beads. After fragmentation, the first-strand cDNA was synthesized using random hexamers, followed by second-strand cDNA synthesis using dUTP for directional library preparation. Libraries were sequenced by Novogene on Illumina NovaSeq 6000 instruments (2 x 150 bp paired end reads). Reads were trimmed and filtered using fastp v1.0.1^42^ using default settings, except for the ambiguous base limit which was set to 15 bases (10%) per read. Read quality was assessed before and after trimming with FastQC v0.12.1, and quality control reports were summarized with MultiQC v1.30^43^. Filtered reads were aligned to the Ensembl mouse reference genome (GRCm39 primary assembly) using HISAT2 v2.2.1^44^. Alignments were converted to BAM format, sorted by genomic coordinate, and indexed using SAMtools v1.22.1^45^. Gene-level counts were generated with featureCounts v2.1.1^46^ by counting paired-end fragments overlapping annotated exons and grouping them by Ensembl gene ID. Counting used the Ensembl release 113 annotation for the GRCm39 assembly and unstranded settings.

### Liver processing for scRNA-seq

Mice were euthanized with an overdose of a cocktail containing 100 mg kg^-1^ ketamine and 10 mg kg^-1^ xylazine diluted in PBS, administered intraperitoneally. The largest lobe of the liver was removed and processed using the Miltenyi Biotec mouse and rat liver perfusion kit (cat no. 130-128-030, Miltenyi Biotec), per the manufacturer’s protocol. Briefly, 8 mL of warm predigestion buffer was added to the gentleMACS Perfuser, and the program was run on the gentleMACS Octo Dissociator with Heaters (cat no. 130-096-427, Miltenyi Biotec) under protocol 37C_m_LIPK_1. After the first pause in the program, the liver was added to the grid and transferred to the gentleMACS Perfuser. At each pause in the program, the buffer was removed and replaced with the appropriate next buffer. After the enzymatic perfusion step, the enzyme mix was transferred to a gentleMACS C tube (cat no. 130-093-237, Miltenyi Biotec). The liver was removed from the gentleMACS Perfuser and placed in the gentleMACS C tube. The liver was then dissociated with the LIPK_HR_1 program. Following completion of this program, cells were passed through a prewetted 100 µm smart strainer (cat no. 130-098-463, Miltenyi Biotec). The gentleMACS C tube was then washed with DMEM (cat no. 11965092, Gibco) containing 10% FBS, and the wash was passed through the strainer. Cells were then centrifuged at 30 x g for 5 minutes at 4 °C to pellet hepatocytes. Hepatocytes were resuspended in 5 mL of cold PBS. Hepatocytes were then overlaid on the debris removal solution mix (cat no. 130-109-398, Miltenyi Biotec) and centrifuged at 500 x g for 10 minutes at 4 °C. Pelleted hepatocytes were then resuspended in 5 mL of cold PBS and counted. The cell count was adjusted according to the manufacturer’s instructions for the Evercode Fixation Kit (ECF2001; Parse Biosciences). Cell libraries were prepared using the Parse Evercode WT Mega v2 (liver; ECW02050; Parse Biosciences) according to the manufacturer’s instructions. Libraries were sequenced on a NovaSeq X Plus with a 25B flow cell (PE150, 2,000-2,500 million reads per lane).

### Lung processing for scRNA-seq

Mice were euthanized with an overdose of a cocktail containing 100 mg kg^-1^ ketamine and 10 mg kg^-1^ xylazine diluted in PBS, administered intraperitoneally. Mice were perfused with 3-5 mL of 2 mM EDTA in PBS. 1 mL of a 20 mg/mL solution of neutral protease (dispase) (cat no. NPRO-LS0210, Worthington) was injected into the mouse trachea, which was then clamped with tweezers. Lungs were then removed and placed into a Petri dish of PBS. Once rinsed, the lung lobes were cut into small pieces and transferred into a gentleMACS C tube (cat no. 130-093-237, Miltenyi Biotec) containing 3 mL of RPMI (cat no. 11875093, Gibco), 15 µg of DNase I (cat no. 4716728001, Sigma), and 5 mg/mL liberase (cat no. NC1179175, Fisher Scientific). Tissue was homogenized in the gentleMACS C tube using the following custom program on the gentleMACS Octo Dissociator with Heaters (cat no. 130-096-427, Miltenyi Biotec)^27^: Spin 300 rpm for 10 seconds and then spin −300 rpm for 10 seconds. Repeat 6 times. Spin 150 rpm for 5 seconds and then spin −150 rpm for 5 seconds. Repeat 2 times. Spin 20 rpm for 5 minutes and then spin −20 rpm for 5 minutes. Repeat 2 times. Ramp 360 rpm for 15 seconds and then ramp −360 rpm for 15 seconds. Repeat 6 times. After termination of the program, cells were passed through a 70 µm smart strainer (cat no. 130-098-462, Miltenyi Biotec) prewetted with PBS, and the strainer was washed with 5 mL of PBS. Cells were centrifuged at 500 x g for 5 minutes at 4 °C and resuspended in 2 mL of 1x cold red blood cell lysis buffer (cat no. 00-4300-54, Invitrogen) for 2 minutes. The reaction was quenched with 13 mL of cold RPMI, and the cells were then centrifuged at 500 x g for 5 minutes. Cell pellets were resuspended in 1 mL of PBS and counted. The cell count was adjusted according to the manufacturer’s instructions for the Evercode Fixation Kit (ECF2001; Parse Biosciences). Cell libraries were prepared using the Evercode WT v2 (lung; ECW02030; Parse Biosciences) kit according to the manufacturer’s instructions. Libraries were sequenced on a NovaSeq X Plus with a 25B flow cell (PE150, 2,000-2,500 million reads per lane).

### scRNA-seq data processing and clustering

FASTQ files were processed using the Trailmaker Pipeline module (Parse Biosciences), which ran split-pipe v1.6.0 for liver and v1.5.1 for lung. Cell barcodes were corrected, and reads were aligned to the Ensembl mouse reference genome (GRCm39 primary assembly, release 113 annotation) using STAR v2.7.11b^47^. Reads were deduplicated using unique molecular identifiers (UMIs), and filtered count matrices were imported into Seurat v5^48^ for downstream analysis. Quality-control thresholds were calculated separately for each sample using three median absolute deviations from the median on the log scale. Liver cells were excluded for low or high total UMI counts, low or high numbers of detected genes, or high mitochondrial UMI percentages. Liver cells with more than 50% mitochondrial UMIs were also excluded^49^. Lung cells were excluded for low total UMI counts, low numbers of detected genes, or high mitochondrial UMI percentages. After initial quality control and before normalization, integration, or clustering, scDblFinder v1.26.9^50^ was applied to raw lung RNA counts separately for each mouse using an expected doublet rate of 2.83%. Cells classified as doublets were removed. For each sample, counts were normalized using SCTransform^51^ and PCA was performed using 3,000 variable genes. Samples were integrated across mice using Harmony^52^ before clustering and UMAP visualization. Liver hepatocytes were reclustered after other cell populations were removed (dims = 1:15, resolution = 0.2) and assigned to hepatic lobule zones based on marker gene expression. Lung cells were reclustered after removing clusters with mixed or unclear cell identities (dims = 1:30, resolution = 1.0). Cell types were assigned based on marker gene expression.

### Quantitative Analysis for Sequencing Data

Throughout quantitative analyses, FDR denotes a Benjamini-Hochberg-adjusted P value.

#### Differential expression and pathway enrichment

For bulk RNA-seq, IFN-treated and PBS-treated mice were compared separately within each of the ten organs. Lowly expressed genes were removed with edgeR (v4.10.1)^53^ filterByExpr (min.count = 10, min.total.count = 15). Counts were normalized by the TMM method and analyzed using limma-voom (limma v3.68.4)^54^ with robust empirical Bayes moderation. P values were adjusted across all tested genes within each organ. Cutoffs for differential expression are outlined in the Results section. For bulk RNA-seq PCA, counts were TMM-normalized, and the 500 genes with the highest variance in log_2_ CPM across the 68 organ samples were used. For GSEA, all genes tested within each organ were ranked by their limma-voom log_2_FC.

For scRNA-seq, raw RNA counts were determined and pseudobulked for each mouse within each hepatic lobule zone, broad lung cell group, or lung cell type. Cell proportions were calculated within each mouse. IFN-treated and PBS-treated mice were compared separately for each population using DESeq2^25^ (three mice per group). Genes with at least 10 counts in at least one mouse were retained. Log_2_FC values were estimated using apeglm^55^ shrinkage, and P values were adjusted across genes within each population. For PCA of the four broad lung cell groups, counts were normalized using the TMM method. The 500 genes with the highest variance in log2 CPM across the 24 pseudobulk profiles (6 mice x 4 cell groups) were used for PCA. For single-cell GSEA, Ensembl gene IDs were mapped to Entrez IDs using clusterProfiler^56^, and genes were ranked by apeglm-shrunken DESeq2 log_2_FC within each hepatic lobule zone, broad lung cell group, or lung cell type. Across bulk and single-cell analyses, preranked GSEA^19^ tested the same mouse MSigDB Hallmark gene sets (release 2026.1.Mm) using fgseaMultilevel (fgsea v1.38.0). Each analysis used 1,000 preliminary permutations, a p-value floor of 10^-10^, and gene set sizes of 10-500 after matching to the ranked genes. P values were adjusted across pathways within each comparison. Pathways with FDR < 0.05 were reported.

#### Comparison of IFN responses across populations

Joint limma-voom models (limma v3.68.4) were run separately for the eight cohort-matched organs, three hepatic lobule zones, four broad lung cell groups, and five alveoli-associated cell types. All models used TMM normalization and limma’s duplicateCorrelation to account for correlations among samples from the same mouse. Low-expression genes were removed using edgeR’s filterByExpr (min.count = 10, min.total.count = 15). For organs and hepatic lobule zones, we applied a single expression filter across all samples in the ~organ x treatment and ~zone x treatment models, respectively. For the lung analyses, we filtered genes separately within each population using ~treatment (PBS versus IFN). Genes had to meet the expression criteria in all four broad lung groups to enter the joint ~cell group x treatment model, or in all five alveoli-associated cell types to enter the joint ~cell type x treatment model.

Separate limma-voom analyses identified protein-coding genes induced in at least one population (IFN-versus-PBS log_2_FC > 1, FDR < 0.05). The joint models estimated log_2_FC in each population and tested whether the IFN response differed across populations using a moderated F test for the treatment-by-population interaction. Interaction P values were adjusted across all genes tested in each model. Induced genes were classified as variably induced if the interaction FDR was < 0.05 and the difference between the largest and smallest population-specific log_2_FC was ≥ 1. To assess the contribution of individual organs, the model was refitted after omitting each organ in turn and after omitting heart and liver together. Each refit counted how many of the original 224 genes retained both criteria. Genes that became ineligible received P = 1 for multiple-testing adjustment.

Pairwise Spearman correlations of joint-model log_2_FC estimates were calculated for induced protein-coding genes and Hallmark IFN-α response genes across the eight cohort-matched organs and, separately, across the five alveoli-associated cell types. The organ analysis also included a third set comprising genes of any biotype with an overall IFN response (FDR < 0.05 by a moderated F test across the eight organ-specific IFN-versus-PBS contrasts).

Coordinated induction of Hallmark IFN-α response genes was compared using ROAST with 99,999 rotations^20^. The organ analysis used 88 genes for the three pairwise comparisons among heart, lung, and liver. The single-cell analyses compared all pairs within each dataset using 87 genes for hepatocyte zones, 88 for broad lung cell groups, and 83 for alveoli-associated cell types. ROAST P values were adjusted across pairs within each analysis. Barcode plots showed the Hallmark genes among all jointly tested genes ranked by the moderated t statistic for each pairwise difference in IFN response.

#### Single-cell IFN scores and baseline expression

IFN module scores were calculated using Seurat AddModuleScore and all 94 mouse Hallmark IFN-α response genes^17^. For each cell, the score was calculated as the mean log-normalized expression of these genes minus the mean expression of control genes matched for abundance. Score distributions were plotted by mouse and population. Individual genes were visualized on UMAPs using log-normalized RNA expression, with cells downsampled to match cell numbers between PBS and IFN groups. Baseline expression was calculated for each alveolar population in each PBS-treated mouse as the mean log_2_(TMM CPM + 1) across the 94 Hallmark IFN-α response genes. All 10 pairwise comparisons were matched by mouse and adjusted using the Tukey method. Individual genes with higher baseline expression in one population or in both endothelial populations were identified using limma-voom, with mouse as a blocking factor. Statistical significance required FDR <0.05 for both the omnibus test (adjusted across 94 genes) and every defining pairwise comparison (adjusted across all 940 comparisons). Each comparison also required a fitted and observed difference of at least 2-fold, consistent direction across all three mice, and at least 5 CPM in each mouse in the population with higher expression. Of the 24 qualifying genes, the 15 with the most consistently elevated baseline expression were displayed. Plots for all analyses were generated in R v4.5.0 or v4.6.0 using Seurat, ggplot2 (v4.0.3), pheatmap (v1.0.13), and limma for barcode plots, or in GraphPad Prism (v10 or v11).

### AI-assisted tools

Chat GPT and Codex (OpenAI, GPT-5.6, GPT-6, GPT-6.1, and GPT-6.2) were used to debug and edit code developed in-house for bulk RNA-seq and single-cell RNA-seq analyses. Code for the limma-voom analyses was drafted using Codex under author direction and reviewed and edited by the authors. ChatGPT and Codex were also used for routine edits to grammar and syntax. The authors take full responsibility for the final code, analyses, and interpretation.

## Supplementary Figures

**Figure S1.**
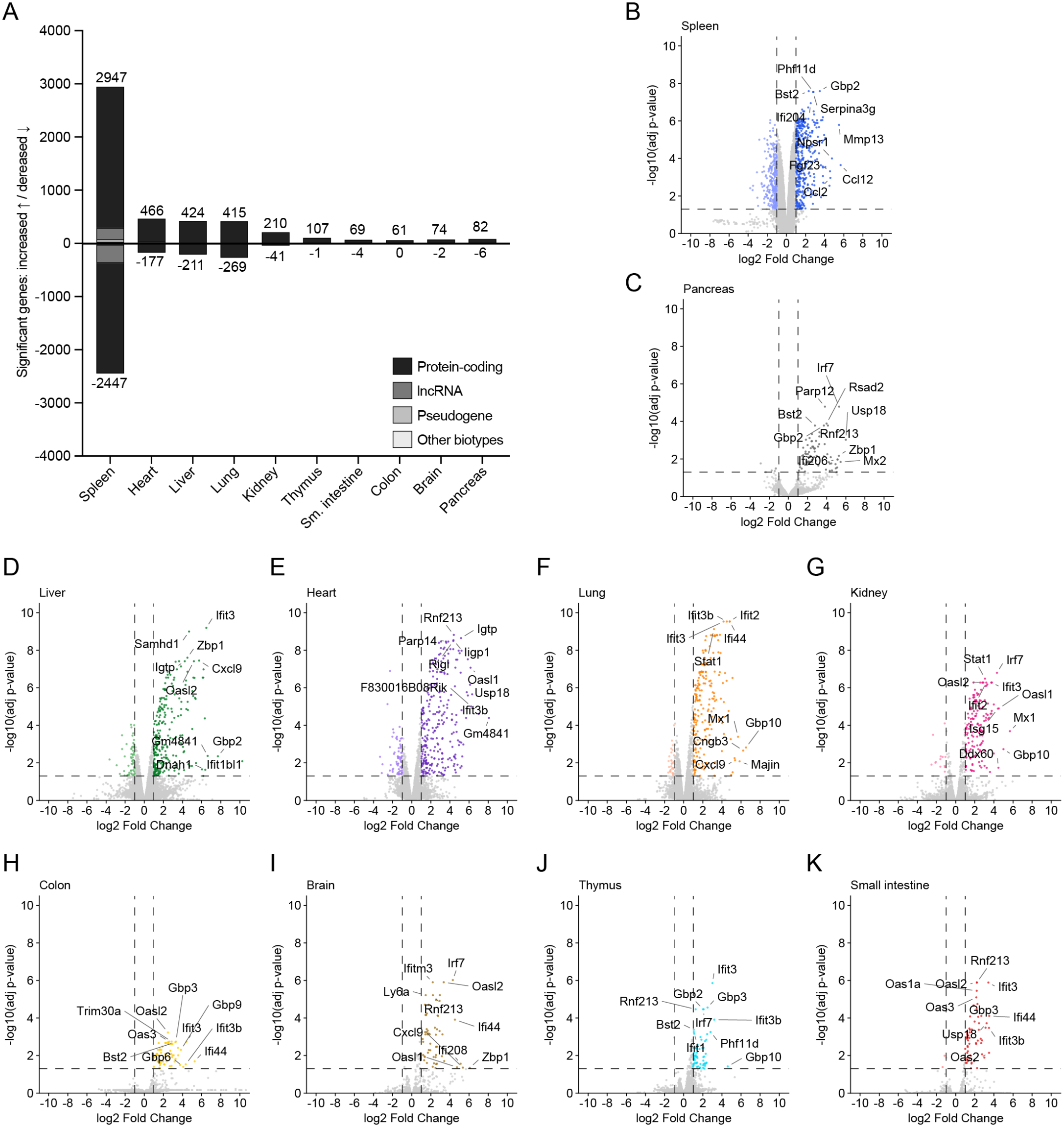
**(A)** Bar chart depicting the number of differentially expressed genes of any biotype in each organ with FDR < 0.05 and no log_2_FC cutoff. **(B-K)** Volcano plots from each organ showing log_2_FC and −log_10_(adjusted p-value) for protein-coding genes in IFN-versus-PBS comparisons using limma-voom. Dashed lines mark log_2_FC = −1 and 1 and FDR = 0.05. Labels identify the five genes with the largest positive log_2_FC among those with FDR < 0.05 and the five genes with the lowest remaining FDR.

**Figure S2.**
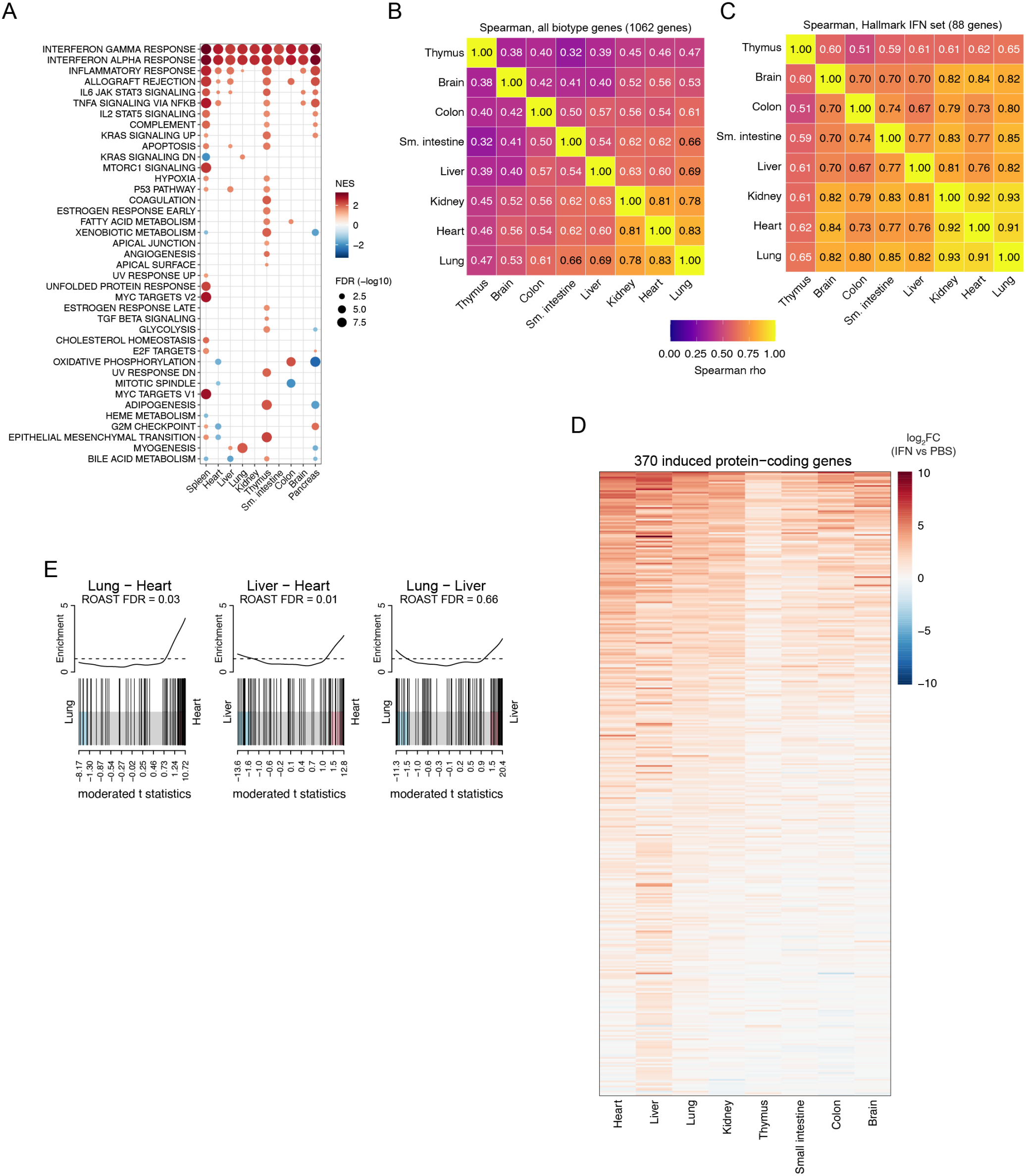
**(A)** GSEA of Hallmark gene sets across ten organs. Color indicates normalized enrichment score (NES), and dot size represents −log_10_(FDR). Only gene sets with FDR < 0.05 are shown. Pathways are ordered by decreasing median NES across the ten organs, calculated before applying the FDR cutoff. **(B**,**C)** Pairwise Spearman correlations (ρ) of IFN-versus-PBS log_2_FC for 1,062 genes of any biotype with a significant overall IFN response (FDR < 0.05; B) or 88 Hallmark IFN-α-response genes (C). Both gene sets passed expression filtering in all eight cohort-matched organs. **(D)** Heatmap of the IFN-versus-PBS log_2_FC of 370 protein-coding genes induced in at least one of the eight cohort-matched organs (log_2_FC > 1, FDR < 0.05), ranked by decreasing mean log_2_FC across organs. Heatmap log_2_FCs were estimated using the limma-voom joint model. For each organ, n=3 PBS-treated and 4 IFN-treated mice, except small intestine (PBS, n=3) and colon (IFN, n=3). **(E)** Barcode plots comparing IFN responses in lung, liver, and heart. Black ticks mark the 88 retained Hallmark IFN-α response genes among 29,358 genes that passed expression filtering in all three organs, ranked by moderated t statistics for differences in IFN-versus-PBS responses. Curves show smoothed relative enrichment; the dashed line indicates no enrichment. End labels identify the group with stronger induction toward each end. ROAST P values were adjusted across the three pairwise comparisons.

**Figure S3.**
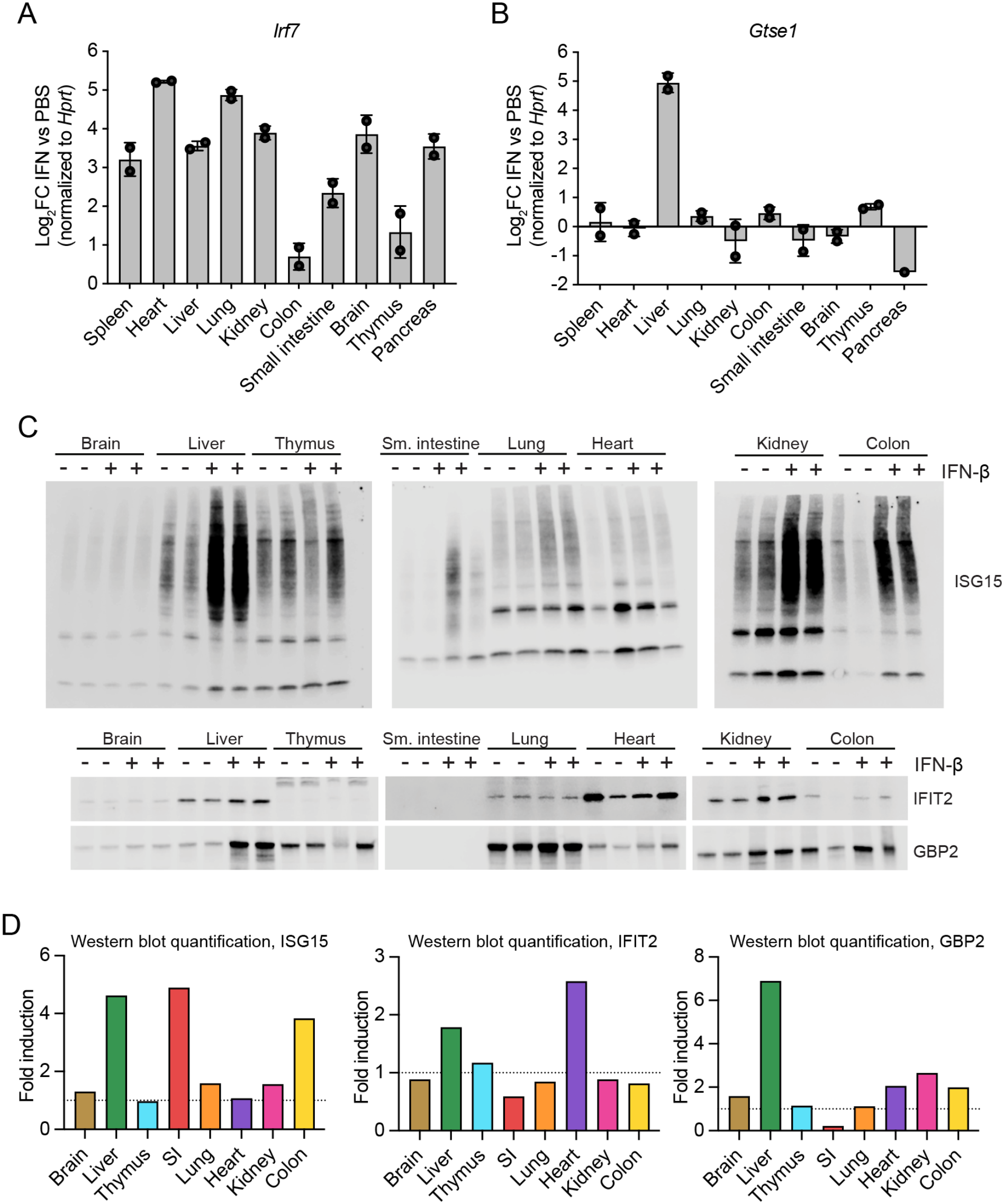
**(A, B)** IFN-versus-PBS log_2_FC for Irf7 (A) and Gtse1 (B) in 10 organs, quantified by RT-qPCR. Dots represent individual IFN-treated mice (n=2) relative to the mean of PBS-treated mice for each tissue (not shown, n=2). Gray bars reflect the mean and error bars show standard deviation. **(C)** Western blots of ISG15, IFIT2, and GPB2 protein abundance in the brain, liver, thymus, small intestine, lung, heart, kidney, and colon of PBS- and IFN-treated mice (n=2 mice per treatment). **(D)** Quantification of ISG protein abundance in tissues from PBS- and IFN-treated mice (n=2 mice per treatment). Band intensities were quantified using Fiji/ImageJ and normalized to total protein abundance in the corresponding lane, as determined by stain-free membrane images. ISG15 and associated ISGylated proteins were included for quantification. Relative protein abundance is expressed as fold change compared to the mean of the PBS-treated controls for each tissue. Each bar represents the mean of 2 IFN-treated mice.

**Figure S4.**
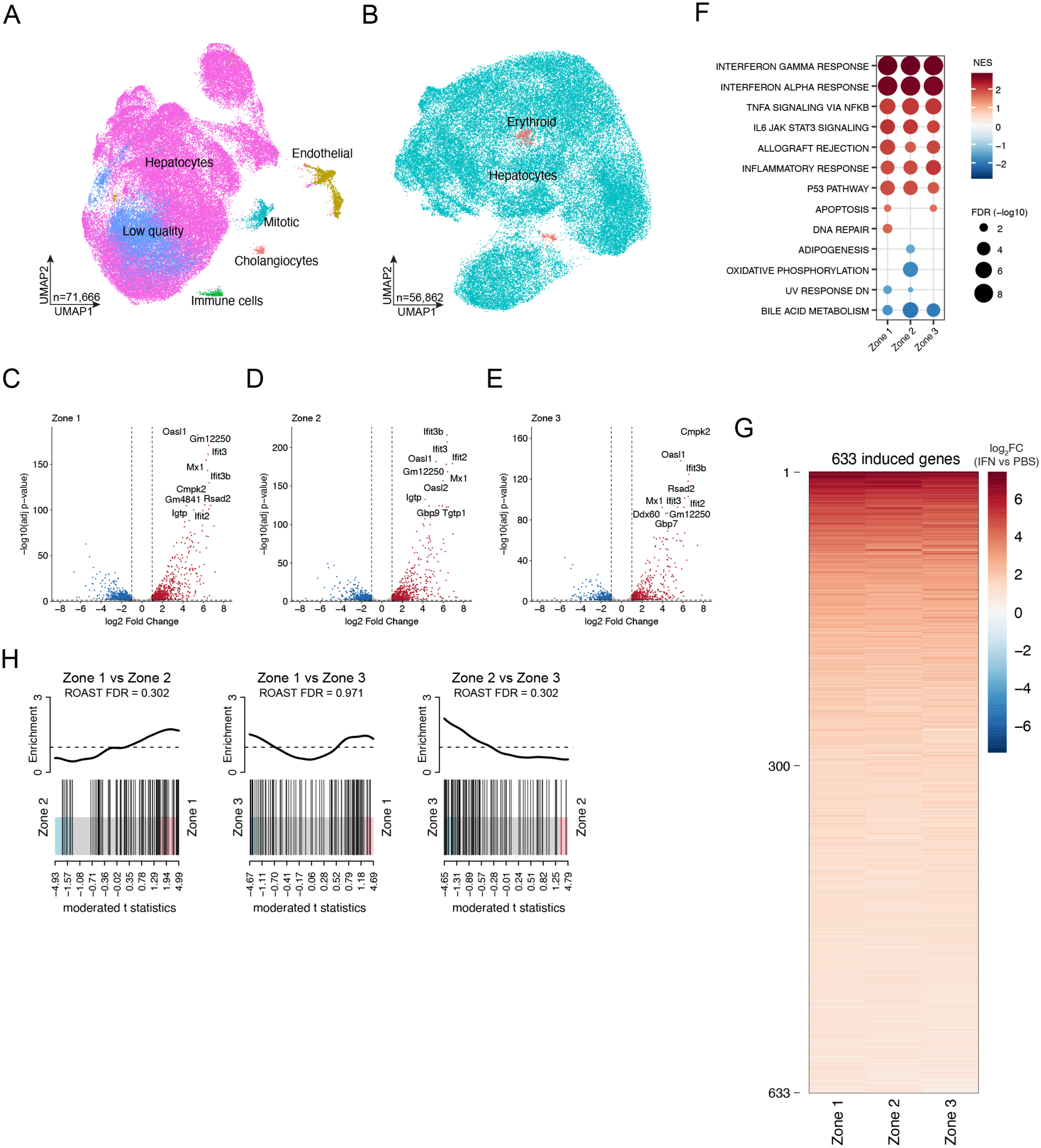
**(A)** UMAP plot of 71,666 liver cells from PBS- and IFN-treated mice (3 per group), colored by cell type. Hepatocytes were enriched by bioinformatically filtering low quality cells and non-hepatocytes. **(B)** UMAP plot of 56,862 cells retained from (A). Erythroid cells were bioinformatically filtered to enrich for hepatocytes shown in Fig 2B. **(C-E)** Volcano plots for zones 1-3 showing apeglm-shrunken log_2_FC and −log_10_(FDR) for IFN-versus-PBS comparisons using DESeq2. Dashed lines mark log_2_FC = −1 and 1 and FDR = 0.05. Labels identify the 10 genes with the lowest FDR in each zone (n = 3 mice per group). **(F)** GSEA of Hallmark gene sets across hepatic lobule zones. Color indicates normalized enrichment score (NES), and dot size represents −log_10_(FDR). Only gene sets with FDR < 0.05 are shown. Pathways are ordered by decreasing median NES across the three zones, calculated before applying the FDR cutoff. **(G)** Heatmap of the IFN-versus-PBS log_2_FC of 633 protein-coding genes induced in at least one of the 3 hepatic lobule zones (log_2_FC > 1, FDR < 0.05), ranked by decreasing mean log_2_FC across zones. Plotted log_2_FCs were estimated using the limma-voom joint model. n=3 mice per group. **(H)** Barcode plots comparing IFN responses in the three liver zones. Black ticks mark the 87 Hallmark IFN-response genes among 20,251 genes that passed expression filtering, ranked by moderated t statistics for differences in IFN-versus-PBS responses. Curves show smoothed relative enrichment; the dashed line indicates no enrichment. End labels identify the group with stronger induction toward each end. ROAST P values were adjusted across the three pairwise comparisons.

**Figure S5.**
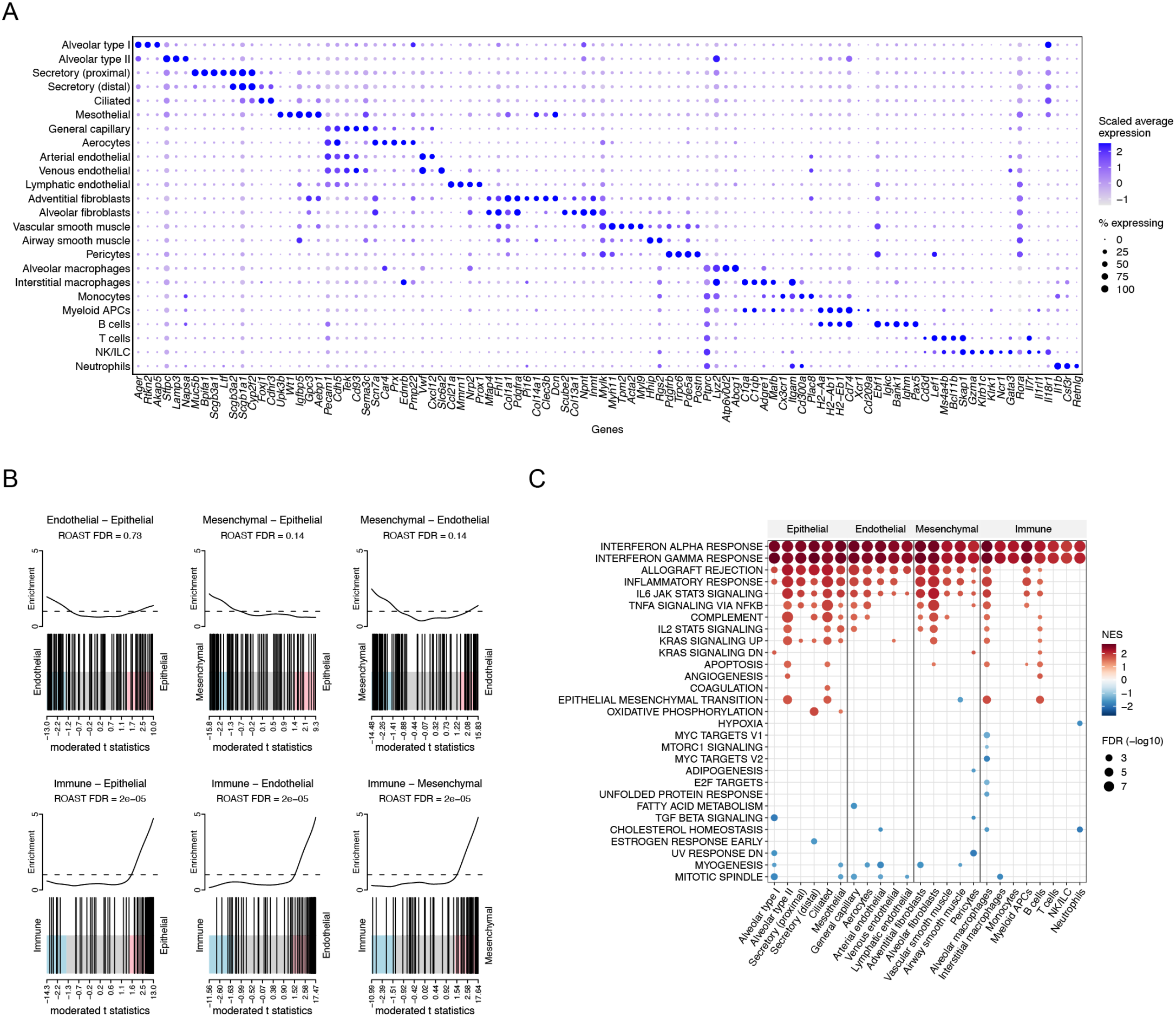
**(A)** Dot plot of selected marker genes across the 24 annotated lung cell types. Dot size indicates the percentage of cells expressing each gene; color indicates average expression scaled within each gene. **(B)** Barcode plots comparing IFN responses across four broad lung cell groups. Black ticks mark the 88 retained Hallmark IFN-response genes among 12,132 genes that passed expression filtering in all four groups, ranked by moderated t statistics for differences in IFN-versus-PBS responses. Curves show smoothed relative enrichment; the dashed line indicates no enrichment. End labels identify the group with stronger induction toward each end. ROAST P values were adjusted across all six pairwise comparisons. **(C)** GSEA of Hallmark gene sets across 24 lung cell types. Color indicates normalized enrichment score (NES), and dot size represents −log_10_(FDR). Only gene sets with FDR < 0.05 are shown. Pathways are ordered by decreasing median NES across the 24 cell types, calculated before applying the FDR cutoff.

## References

1. Pestka, S., Krause, C. D. & Walter, M. R. Interferons, interferon-like cytokines, and their receptors. Immunol Rev 202, 8–32 (2004). 10.1111/j.0105-2896.2004.00204.x

2. Schoggins, J. W. Interferon-Stimulated Genes: What Do They All Do? Annu Rev Virol 6, 567–584 (2019). 10.1146/annurev-virology-092818-015756

3. de Veer, M. J. et al. Functional classification of interferon-stimulated genes identified using microarrays. J Leukoc Biol 69, 912–920 (2001).

4. Der, S. D., Zhou, A., Williams, B. R. & Silverman, R. H. Identification of genes differentially regulated by interferon alpha, beta, or gamma using oligonucleotide arrays. Proc Natl Acad Sci U S A 95, 15623–15628 (1998). 10.1073/pnas.95.26.15623

5. Lanford, R. E. et al. Genomic response to interferon-alpha in chimpanzees: implications of rapid downregulation for hepatitis C kinetics. Hepatology 43, 961–972 (2006). 10.1002/hep.21167

6. Wieland, S. F. et al. Searching for interferon-induced genes that inhibit hepatitis B virus replication in transgenic mouse hepatocytes. J Virol 77, 1227–1236 (2003). 10.1128/jvi.77.2.1227-1236.2003

7. Akeno, N. et al. IFN-alpha mediates the development of autoimmunity both by direct tissue toxicity and through immune cell recruitment mechanisms. J Immunol 186, 4693–4706 (2011). 10.4049/jimmunol.1002631

8. Shaw, A. E. et al. Fundamental properties of the mammalian innate immune system revealed by multispecies comparison of type I interferon responses. PLoS Biol 15, e2004086 (2017). 10.1371/journal.pbio.2004086

9. Pulverer, J. E. et al. Temporal and spatial resolution of type I and III interferon responses in vivo. J Virol 84, 8626–8638 (2010). 10.1128/JVI.00303-10

10. Wang, Y. et al. Interferon stimulated immune profile changes in a humanized mouse model of HBV infection. Nat Commun 14, 7393 (2023). 10.1038/s41467-023-43078-5

11. Mostafavi, S. et al. Parsing the Interferon Transcriptional Network and Its Disease Associations. Cell 164, 564–578 (2016). 10.1016/j.cell.2015.12.032

12. Bejjani, A. T. et al. Gene regulatory networks define human airway epithelial cell types and their distinct responses to type I interferon. bioRxiv (2026). 10.64898/2026.05.09.724010

13. Cui, A. et al. Dictionary of immune responses to cytokines at single-cell resolution. Nature 625, 377–384 (2024). 10.1038/s41586-023-06816-9

14. Gal-Oz, S. T. et al. Microheterogeneity in the Kinetics and Sex-Specific Response to Type I IFN. J Immunol 213, 96–104 (2024). 10.4049/jimmunol.2300453

15. Wang, X. et al. Single-cell transcriptomics reveals a compartmentalized antiviral interferon response in the nasal epithelium of mice. J Virol 99, e0141324 (2025). 10.1128/jvi.01413-24

16. Law, C. W., Chen, Y., Shi, W. & Smyth, G. K. voom: Precision weights unlock linear model analysis tools for RNA-seq read counts. Genome Biol 15, R29 (2014). 10.1186/gb-2014-15-2-r29

17. Castanza, A. S. et al. Extending support for mouse data in the Molecular Signatures Database (MSigDB). Nat Methods 20, 1619–1620 (2023). 10.1038/s41592-023-02014-7

18. Liberzon, A. et al. The Molecular Signatures Database (MSigDB) hallmark gene set collection. Cell Syst 1, 417–425 (2015). 10.1016/j.cels.2015.12.004

19. Subramanian, A. et al. Gene set enrichment analysis: a knowledge-based approach for interpreting genome-wide expression profiles. Proc Natl Acad Sci U S A 102, 15545–15550 (2005). 10.1073/pnas.0506580102

20. Wu, D. et al. ROAST: rotation gene set tests for complex microarray experiments. Bioinformatics 26, 2176–2182 (2010). 10.1093/bioinformatics/btq401

21. Utrera, R., Collavin, L., Lazarevic, D., Delia, D. & Schneider, C. A novel p53-inducible gene coding for a microtubule-localized protein with G2-phase-specific expression. EMBO J 17, 5015–5025 (1998). 10.1093/emboj/17.17.5015

22. Guilliams, M. et al. Spatial proteogenomics reveals distinct and evolutionarily conserved hepatic macrophage niches. Cell 185, 379–396 e338 (2022). 10.1016/j.cell.2021.12.018

23. Paris, J. & Henderson, N. C. Liver zonation, revisited. Hepatology 76, 1219–1230 (2022). 10.1002/hep.32408

24. Halpern, K. B. et al. Single-cell spatial reconstruction reveals global division of labour in the mammalian liver. Nature 542, 352–356 (2017). 10.1038/nature21065

25. Love, M. I., Huber, W. & Anders, S. Moderated estimation of fold change and dispersion for RNA-seq data with DESeq2. Genome Biol 15, 550 (2014). 10.1186/s13059-014-0550-8

26. Gillich, A. et al. Capillary cell-type specialization in the alveolus. Nature 586, 785–789 (2020). 10.1038/s41586-020-2822-7

27. Hurskainen, M. et al. Single cell transcriptomic analysis of murine lung development on hyperoxia-induced damage. Nat Commun 12, 1565 (2021). 10.1038/s41467-021-21865-2

28. Tsukui, T. et al. Collagen-producing lung cell atlas identifies multiple subsets with distinct localization and relevance to fibrosis. Nat Commun 11, 1920 (2020). 10.1038/s41467-020-15647-5

29. Gaddis, N. et al. LungMAP Portal Ecosystem: Systems-level Exploration of the Lung. Am J Respir Cell Mol Biol 70, 129–139 (2024). 10.1165/rcmb.2022-0165OC

30. Schupp, J. C. et al. Integrated Single-Cell Atlas of Endothelial Cells of the Human Lung. Circulation 144, 286–302 (2021). 10.1161/CIRCULATIONAHA.120.052318

31. Robinson, M. D. & Oshlack, A. A scaling normalization method for differential expression analysis of RNA-seq data. Genome Biol 11, R25 (2010). 10.1186/gb-2010-11-3-r25

32. Muller, U. et al. Functional role of type I and type II interferons in antiviral defense. Science 264, 1918–1921 (1994). 10.1126/science.8009221

33. Desai, N. et al. Temporal and spatial heterogeneity of host response to SARS-CoV-2 pulmonary infection. Nat Commun 11, 6319 (2020). 10.1038/s41467-020-20139-7

34. Metz-Zumaran, C. et al. The population context is a driver of the heterogeneous response of epithelial cells to interferons. Mol Syst Biol 20, 242–275 (2024). 10.1038/s44320-024-00011-2

35. Bolen, C. R., Ding, S., Robek, M. D. & Kleinstein, S. H. Dynamic expression profiling of type I and type III interferon-stimulated hepatocytes reveals a stable hierarchy of gene expression. Hepatology 59, 1262–1272 (2014). 10.1002/hep.26657

36. Li, N. et al. Intrahepatic transcriptomics reveals gene signatures in chronic hepatitis B patients responded to interferon therapy. Emerg Microbes Infect 11, 1876–1889 (2022). 10.1080/22221751.2022.2100831

37. Sarasin-Filipowicz, M. et al. Interferon signaling and treatment outcome in chronic hepatitis C. Proc Natl Acad Sci U S A 105, 7034–7039 (2008). 10.1073/pnas.0707882105

38. Monk, P. D. et al. Nebulised interferon beta-1a (SNG001) in the treatment of viral exacerbations of COPD. Respir Res 25, 228 (2024). 10.1186/s12931-024-02854-7

39. Kavanagh, D. et al. Type I interferon causes thrombotic microangiopathy by a dose-dependent toxic effect on the microvasculature. Blood 128, 2824–2833 (2016). 10.1182/blood-2016-05-715987

40. Liu, Y. et al. Activated STING in a vascular and pulmonary syndrome. N Engl J Med 371, 507–518 (2014). 10.1056/NEJMoa1312625

41. Schindelin, J. et al. Fiji: an open-source platform for biological-image analysis. Nat Methods 9, 676–682 (2012). 10.1038/nmeth.2019

42. Chen, S. fastp 1.0: An ultra-fast all-round tool for FASTQ data quality control and preprocessing. Imeta 4, e70078 (2025). 10.1002/imt2.70078

43. Ewels, P., Magnusson, M., Lundin, S. & Kaller, M. MultiQC: summarize analysis results for multiple tools and samples in a single report. Bioinformatics 32, 3047–3048 (2016). 10.1093/bioinformatics/btw354

44. Kim, D., Paggi, J. M., Park, C., Bennett, C. & Salzberg, S. L. Graph-based genome alignment and genotyping with HISAT2 and HISAT-genotype. Nat Biotechnol 37, 907–915 (2019). 10.1038/s41587-019-0201-4

45. Danecek, P. et al. Twelve years of SAMtools and BCFtools. Gigascience 10 (2021). 10.1093/gigascience/giab008

46. Liao, Y., Smyth, G. K. & Shi, W. featureCounts: an efficient general purpose program for assigning sequence reads to genomic features. Bioinformatics 30, 923–930 (2014). 10.1093/bioinformatics/btt656

47. Dobin, A. et al. STAR: ultrafast universal RNA-seq aligner. Bioinformatics 29, 15–21 (2013). 10.1093/bioinformatics/bts635

48. Hao, Y. et al. Dictionary learning for integrative, multimodal and scalable single-cell analysis. Nat Biotechnol 42, 293–304 (2024). 10.1038/s41587-023-01767-y

49. MacParland, S. A. et al. Single cell RNA sequencing of human liver reveals distinct intrahepatic macrophage populations. Nat Commun 9, 4383 (2018). 10.1038/s41467-018-06318-7

50. Germain, P. L., Lun, A., Garcia Meixide, C., Macnair, W. & Robinson, M. D. Doublet identification in single-cell sequencing data using scDblFinder. F1000Res 10, 979 (2021). 10.12688/f1000research.73600.2

51. Hafemeister, C. & Satija, R. Normalization and variance stabilization of single-cell RNA-seq data using regularized negative binomial regression. Genome Biol 20, 296 (2019). 10.1186/s13059-019-1874-1

52. Korsunsky, I. et al. Fast, sensitive and accurate integration of single-cell data with Harmony. Nat Methods 16, 1289–1296 (2019). 10.1038/s41592-019-0619-0

53. Chen, Y., Chen, L., Lun, A. T. L., Baldoni, P. L. & Smyth, G. K. edgeR v4: powerful differential analysis of sequencing data with expanded functionality and improved support for small counts and larger datasets. Nucleic Acids Res 53 (2025). 10.1093/nar/gkaf018

54. Ritchie, M. E. et al. limma powers differential expression analyses for RNA-sequencing and microarray studies. Nucleic Acids Res 43, e47 (2015). 10.1093/nar/gkv007

55. Zhu, A., Ibrahim, J. G. & Love, M. I. Heavy-tailed prior distributions for sequence count data: removing the noise and preserving large differences. Bioinformatics 35, 2084–2092 (2019). 10.1093/bioinformatics/bty895

56. Wu, T. et al. clusterProfiler 4.0: A universal enrichment tool for interpreting omics data. Innovation (Camb) 2, 100141 (2021). 10.1016/j.xinn.2021.100141

